# Splice isoforms of *VPS35L* with opposing effects on endosomal recycling

**DOI:** 10.64898/2026.12.09.772560

**Authors:** Jeffrey Huang, Amika Singla, Jianyi Yin, Qi Liu, Rodrigo Galicia Pereyra, Daniel D. Billadeau, Baoyu Chen, Ezra Burstein

## Abstract

The Retriever complex, composed of VPS35L, VPS26C and VPS29, recognizes endosomal membrane proteins for recycling. This process is possible through the actions of Retriever and two key complexes it interacts with, the COMMD/CCDC22/CCDC93 (CCC) complex and the WASH actin-nucleating complex. How Retriever function is regulated remains largely unknown. In this study, we identify an endogenously expressed splice isoform of VPS35L lacking an internal segment encoded by exons 13 and 14. Loss of these residues does not affect interactions with VPS29 and CCC but impairs binding to VPS26C and association with the WASH complex, which can be explained by molecular modeling of the splice isoform. As the splice isoform has reduced recruitment to endosomes, this results in cytosolic sequestration of the CCC complex and an endosomal phenotype of reduced CCC function, including reduced cargo recycling. Moreover, when co-expressed with full length VPS35L, the splice isoform competes for CCC binding and acts as an endogenous inhibitor of Retriever and CCC functions. In sum, we uncover a role for alternative splicing of *VPS35L* in the regulation of endosomal recycling.

## Introduction

Following internalization, integral membrane proteins can be selectively exported back to the cell surface for reuse. Recycling from endosomes adds to the cell surface abundance of many proteins, and is consequently central to processes including nutrient uptake, cell adhesion, and cell-cell signaling. Accordingly, disruptions to the protein apparatus governing the recycling pathway are linked to both developmental and age-related disorders (1–3).

Two key components of the recycling pathway are the evolutionarily related Retromer and Retriever complexes, which recognize client proteins for recycling, so-called cargo proteins, at the cytosolic face of the endosome. Retromer, composed of the proteins VPS35, VPS26A/B and VPS29, is near ubiquitous among eukaryotes (4–7). Retriever, which shares the VPS29 subunit but includes distantly related homologs VPS35L and VPS26C, is conserved among a narrower range of eukaryotic organisms (8, 9). Structural studies of the two complexes have determined an analogous architecture, with VPS35 or VPS35L acting as a flexible scaffold, linked to the other two subunits at either end of the scaffold (10–12). Within Retriever, a highly conserved pocket formed at the interface between VPS35L and VPS26C binds members of the sorting nexin family of proteins (13, 14), which themselves directly bind to motifs found on the cytosolic tails of membrane proteins (15). VPS35L additionally forms interactions with subunits of the COMMD/CCDC22/CCDC93 (CCC) complex (3, 10–12, 16, 17), but the precise role of the larger

Retriever-CCC assembly within the recycling pathway remains unresolved. Retromer, Retriever and CCC interact with the WASH regulatory complex (18–20), which coordinates with the Arp2/3 complex to polymerize and build branched actin networks on the endosomal surface (21), an essential event for the export of Retriever and Retromer-dependent cargoes (22). The CCC complex has been shown to negatively regulate WASH complex recruitment to endosomes through the modulation of phosphatidylinositol-3-phosphate levels (23), but the contribution of Retriever subunits to this interaction remains unclear.

Alternative splicing expands protein diversity by generating isoforms with different sets of functional domains (24). For components of multiprotein complexes, these differences can alter their distribution across complexes in cells. This principle was recently demonstrated by the discovery of an N-terminally-extended isoform of VPS29, termed VPS29C, that assembles into Retromer but exhibits reduced interactions with Retromer-associated factors and Retriever (25). Here, we report the discovery of a naturally occurring VPS35L splice isoform generated by skipping of exons 13 and 14. We show that the splice isoform exhibits reduced interactions with VPS26C and WASH while maintaining interactions with CCC, and functions as a broad antagonist of endosomal recycling.

## Results

### A VPS35L splice isoform lacking exons 13 and 14 is broadly expressed

Recently, alternative splicing of VPS29 was reported as a mechanism modulating endosomal protein recycling. Given our observation that immunoblotting for VPS35L produces multiple immunoreactive bands, we started by investigating whether these additional immunoreactive bands could represent VPS35L isoforms. We performed immunoprecipitation of VPS35L from mouse liver lysates and examined immunodepletion and the eluted material by immunoblotting. In addition to a predominant band corresponding to the expected molecular weight of VPS35L, we observed a lower molecular weight band which was depleted from the post-immunoprecipitation supernatant and enriched in the bead-bound fraction (Fig. 1A), raising the possibility that additional VPS35L-derived protein species may be present endogenously.

**Figure 1.**
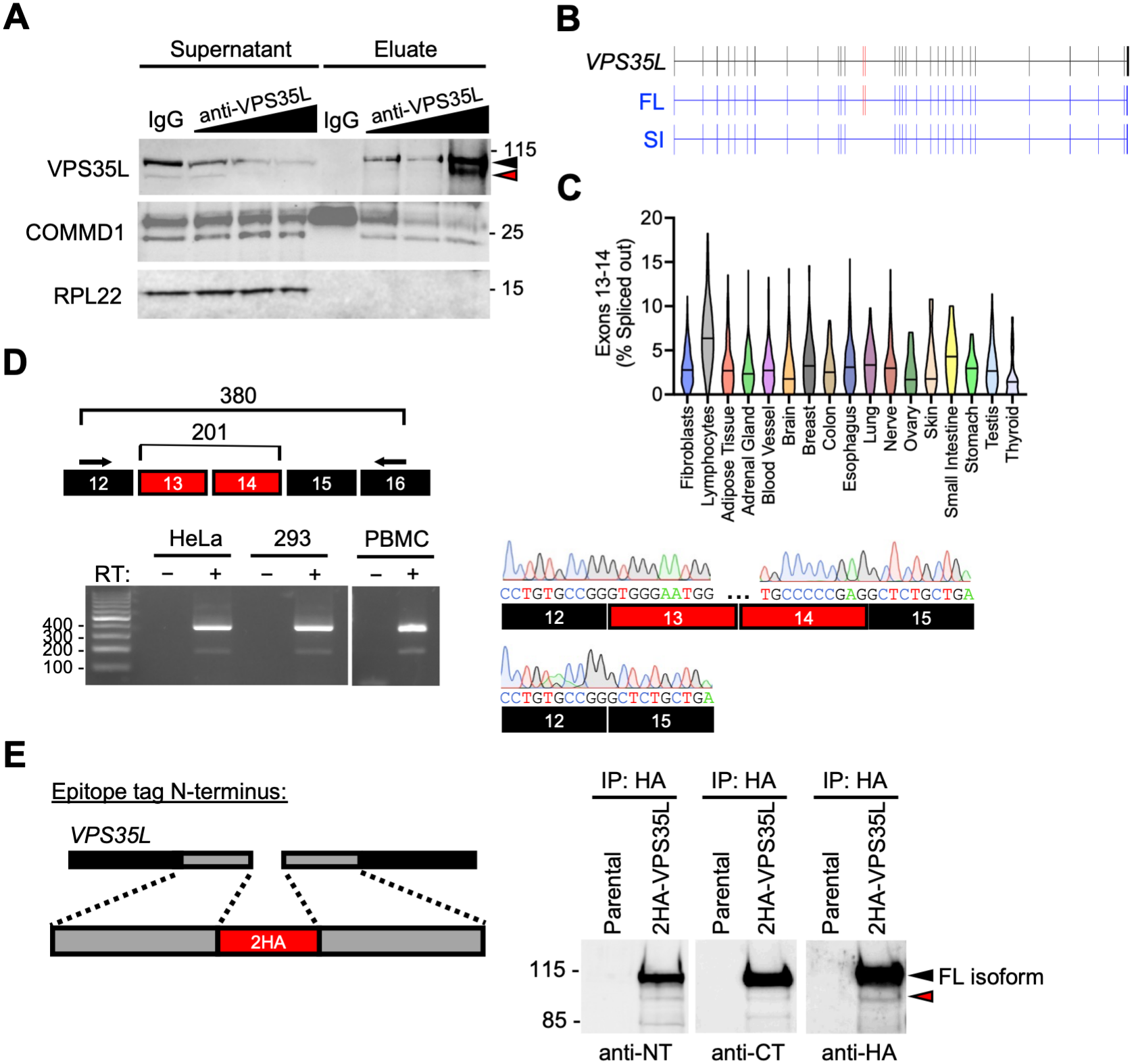
**A.** Endogenous VPS35L was immunoprecipitated from mouse liver lysate using increasing amounts of anti-VPS35L serum or control IgG. Post-immunoprecipitation supernatants and eluates were analyzed by immunoblotting for VPS35L, COMMD1 and RPL22 (unrelated loading control). The full-length VPS35L species is indicated by the black arrowhead and a lower-molecular-weight species by the red arrowhead. **B.** Schematic of long-read RNA sequencing reads aligned to the *VPS35L* locus, showing transcripts corresponding to the full-length (FL) isoform and an alternatively spliced isoform (SI) lacking exons 13 and 14. **C.** VPS35L splice-junction reads supporting exon 12-15 joining in GTEx samples, expressed as a percentage of total junction reads grouped by sample type and visualized as violin plots. The analysis was restricted to the top 10% of samples ranked by total junction read coverage. Horizontal lines indicate the median. **D.** RT-PCR analysis of VPS35L transcripts using primers in exons 12 and 16. Expected product sizes for the canonically spliced junctions (380 bp) and the exons 13-14 skipped isoform (179 bp) are indicated. RNA from HeLa cells, 293 cells and human peripheral blood mononuclear cells (PBMCs) was analyzed with (+) or without (−) reverse transcriptase. Representative Sanger sequencing traces are shown indicating their alignment to the exon 12-13 and exon 14-15 junctions of the full-length transcript and the exon 12-15 junction of the splice isoform. **E.** Strategy for endogenous N-terminal tagging of VPS35L. A repair template encoding a 2×HA epitope was introduced near the endogenous VPS35L N-terminus. VPS35L was immunoprecipitated with anti-HA from parental and 2×HA-VPS35L 293F cells, and eluates were analyzed by immunoblotting with antibodies recognizing the VPS35L N-terminus (NT), VPS35L C-terminus (CT) or HA. Arrowheads indicate full-length VPS35L (black) and a lower molecular weight VPS35L species (red). All pulldown experiments were performed at least three times, representative results shown.

We next asked whether alternative splicing could provide a mechanism for generating such proteins. Analysis of publicly available long-read RNA sequencing data identified a subpopulation of VPS35L transcripts lacking both exons 13 and 14 in human cell lines (Fig. 1B) accounting for up to 6% of transcripts in the sampled cell lines (Fig. S1A). Interestingly, this splicing event maintains reading frame with the subsequent exons, predicting that the encoded protein would lack a stretch of internal sequence corresponding to amino acids 342 to 408 in the canonical isoform. Searching the sequence spanning the exon 12-15 junction identified transcripts encoding the same junction in multiple vertebrate species (Fig. S1B), suggesting that the production of this splice isoform is evolutionarily conserved in vertebrates. Analysis of GTEx and SRA-deposited sequencing detected reads supporting the exon 12-15 junction across multiple human tissues (Fig. 1C, S1C). Additionally, these data showed elevated sequencing coverage of intron 12, which was apparent even in libraries prepared from fractionated cytosol (Fig. S1D). Slow removal of intron 12 would widen the window for the generation of junctions utilizing competing sets of splice sites such as the junction between exons 12 and 15 (Fig. S1E).

Consistent with the RNA sequencing analysis, RT-PCR using primers flanking the skipped exons produced two bands, which when sequenced, corresponded to the full length (FL) and splice isoforms (SI) (Fig. 1D). Additionally, a primer spanning the exon 12-15 junction, uniquely present in the splice isoform, amplified products from human cells and multiple mouse tissues, which upon sequencing, corresponded to the expected SI transcript (Fig. S1F, S1G). Finally, to confirm whether immunoreactive bands corresponded to a true VPS35L product and not a cross-reactive contaminant, we used CRISPR/Cas9 to introduce two tandem HA tags in frame with the start codon in the endogenous VPS35L gene (Fig. S1H, S1I). Using this line, we immunoprecipitated VPS35L and probed the eluate using antibodies recognizing epitopes in either the N-terminus or C-terminus of the VPS35L protein, or the introduced tandem HA tag. A lower molecular weight band migrating at the predicted size of the VPS35L splice isoform was detectable by all three antibodies, consistent with this being a VPS35L protein species of lower molecular weight but preserved N- and C-termini (Fig. 1E). Thus, we concluded that an alternatively spliced VPS35L transcript is broadly expressed in mammalian tissues and among other vertebrates, alongside a protein species corresponding to its expected molecular weight.

### The VPS35L splice isoform exhibits impaired VPS26C binding

Next, we turned our attention to the potential impact of splicing out exons 13 and 14 on the encoded VPS35L protein. Examination of the experimental structure of Retriever showed that the deleted residues fall within a region of VPS35L that participates in VPS26C interactions (Fig. 2A). In line with the possibility that the internal deletion may impair VPS35L docking with VPS26C, AlphaFold modeling of the complex containing VPS35L SI exhibited greater variation in the positioning of VPS26C compared to complexes containing VPS35L FL (Fig. S2A, S2B). When modeled in isolation, the N- and C-terminal segments of VPS35L SI immediately adjacent to the skipped region adopted structures similar to the corresponding regions of VPS35L FL (Fig. S2C), suggesting that the heterogeneity observed is restricted to models generated with all three subunits.

**Figure 2.**
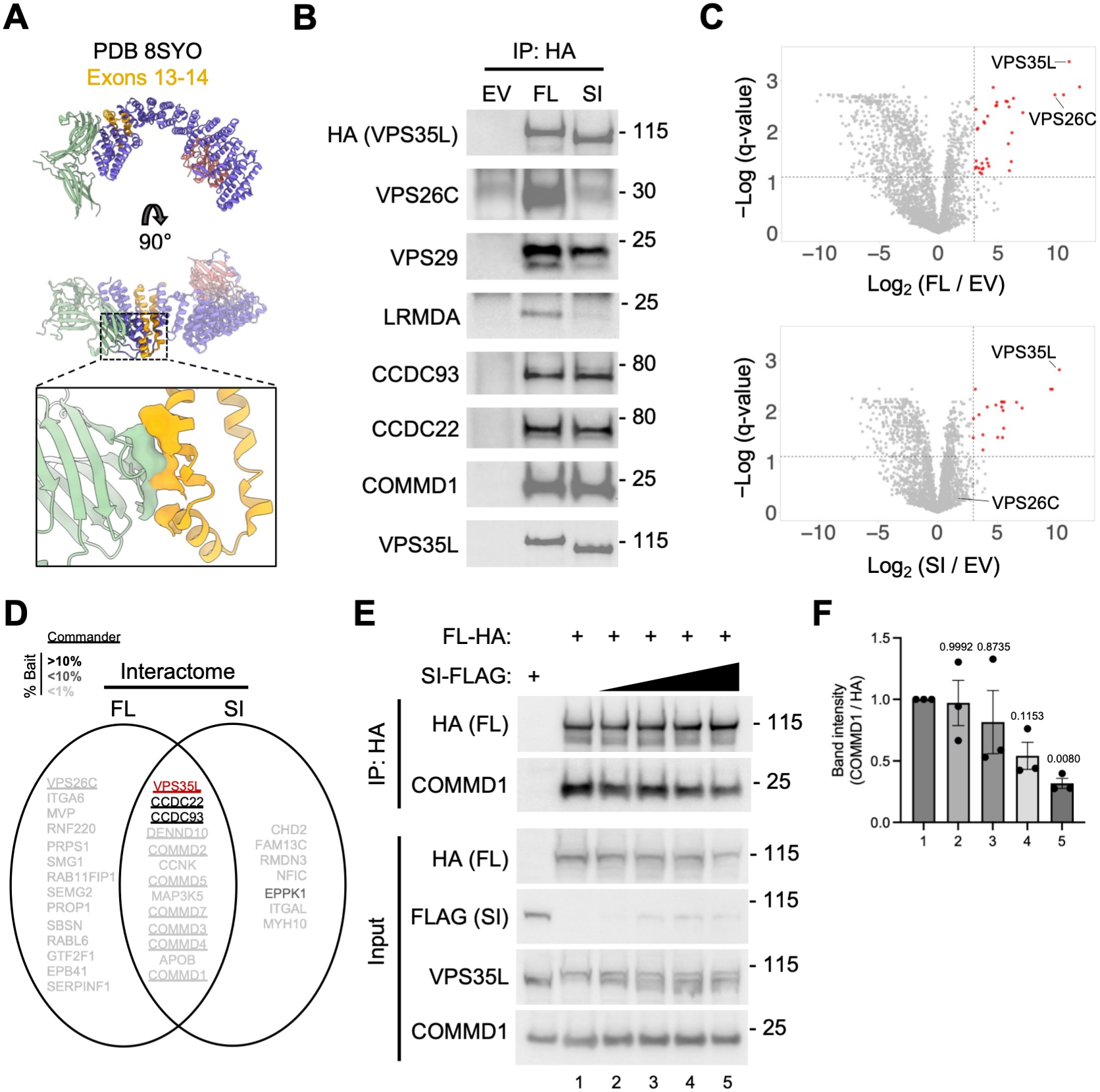
**A.** Cryo-EM structure of the Retriever complex (PDB 8SYO) analyzed in UCSF ChimeraX, with VPS35L residues encoded by exons 13–14 highlighted in gold. The structure is shown in two orientations. **B.** HA immunoprecipitation from VPS35L-knockout HeLa cells reconstituted with empty vector (EV), HA-tagged VPS35L FL, or HA-tagged VPS35L SI, followed by immunoblotting for the indicated proteins. **C.** Volcano plots summarizing proteomic results of proteins co-immunoprecipitating with VPS35L FL or SI relative to EV. Two-sided Student’s t-test and Benjamini-Hochberg false discovery rate (FDR) correction were applied in data analyses. Selected components of the Retriever and CCC complexes are labeled. Proteins passing an arbitrary fold-change cutoff [Log2 (fold-change) > 3] are shown in red. **D.** Venn Diagram visualization of the proteins passing the cutoff shown in C. Underlined proteins are known components of the Commander super-complex. Gene names are shaded by percent abundance of bait, the average of the two quantities from both pulldowns was used for proteins found in the overlap. **E.** HA immunoprecipitation from cells transfected with constant amounts of HA-tagged VPS35L FL together with increasing amounts of VPS35L SI. Cells transfected with only FLAG-tagged VPS35L SI are included as controls. Precipitates were analyzed by immunoblotting for the indicated proteins. **F.** Quantification of COMMD1 in E by band densitometry, normalized to HA (VPS35L FL). Three independent experiments are shown, bars reflect the mean, and error bars represent the standard error of the mean, statistical significance was assessed by one-way ANOVA with Dunnett’s multiple-comparisons test, p-values comparing to lane 1 as labelled in E are shown above each bar.

To test these predictions, we used a HeLa VPS35L knockout cell line to generate cell lines stably reconstituted with HA-tagged VPS35L FL or SI (Fig. S2D). HA immunoprecipitation followed by immunoblotting revealed reduced association of VPS26C with VPS35L SI compared to FL (Fig. 2B). Coprecipitating LRMDA with VPS35L SI was also reduced, in line with its requirement for an interface formed by both VPS35L and VPS26C for its association with the Retriever complex (13); in contrast, binding of CCC subunits was largely preserved (Fig. 2B). Broader analysis of the immunoprecipitating proteins by quantitative mass spectrometry further confirmed that VPS35L SI associates with CCC with similar efficiency to VPS35L FL, but does not bind efficiently with VPS26C (Fig. 2C, 2D). As both isoforms could bind to CCC, we further asked if the splice isoform could compete with VPS35L FL for CCC association. Indeed, increased VPS35L SI expression reduced in a dose-dependent manner the association of VPS35L FL with the CCC subunit COMMD1 (Fig. 2E, F), consistent with the two isoforms competing for access to shared CCC interactors.

### VPS35L SI exhibits altered endosomal localization and impairs cargo trafficking

We next examined the cellular localization of VPS35L FL and SI in our reconstituted cell lines. In contrast to VPS35L FL, VPS35L SI exhibited reduced localization in early endosomes where the WASH complex subunit, FAM21, is present (Fig. S2E, S2F). We next investigated the potential impact of VPS35L SI expression on cargo trafficking. The endosomal and plasma membrane distributions of Integrins α5 and β1, established Retriever cargo proteins (8, 10, 13), were examined by immunofluorescence staining. As expected, loss of VPS35L led to reduced plasma membrane localization and concurrent endosomal trapping of these integrins, consistent with defective endosomal recycling (Fig. 3A, 3E, empty vector panels). This phenotype was completely rescued by stable re-expression of VPS35L FL, but cells expressing VPS35L SI exhibited limited rescue, and continued to display reduced surface expression and increased endosomal trapping compared with cells expressing VPS35L FL (Fig. 3B, 3F). Flow cytometry analysis of surface integrin levels confirmed these results (Fig. 3C, 3D, 3G, 3H). These effects were not restricted to integrins, as the endosomal trapping of Notch2, a protein cargo previously demonstrated to be regulated by the CCC complex for its recycling to the plasma membrane (26), was also increased in cells expressing the splice isoform (Fig. S3A, S3B).

**Figure 3.**
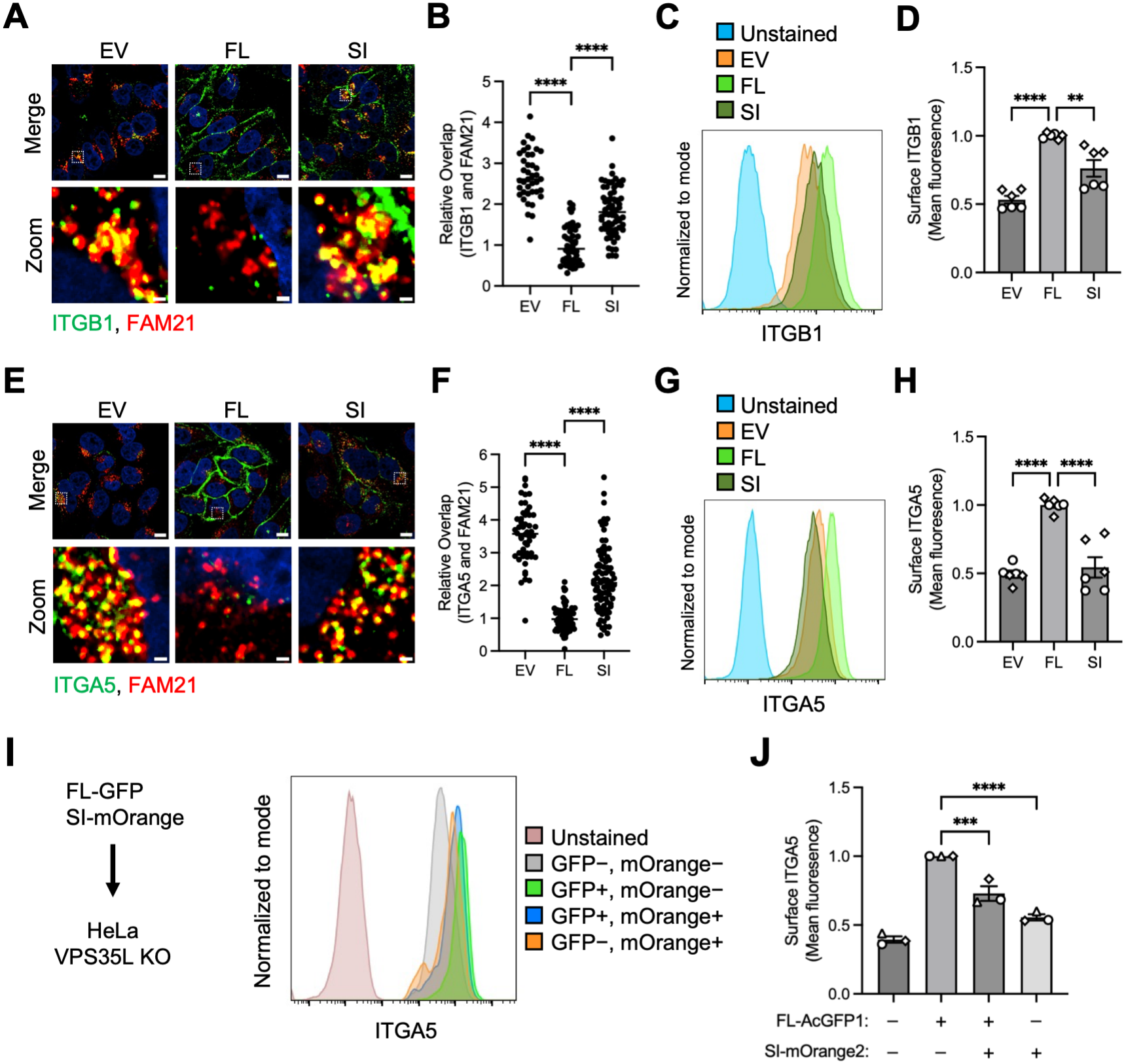
**A.** Representative confocal images of ITGB1 in VPS35L-knockout HeLa cells reconstituted with EV, VPS35L FL, or VPS35L SI. **B.** Quantification of the Integrin-FAM21 colocalization using Manders’ coefficient and plotted relative to the FL condition. **C.** Representative flow cytometry histograms for ITGB1 surface staining in the indicated conditions. **D.** Surface abundance was quantified by mean fluorescence intensity (MFI) and plotted relative to the FL condition. **E.** Image analysis of ITGA5 localization (similar to A). **F.** Quantification of endosomal retention of ITGA5, as was done in B. **G.** Surface expression of ITGA5 by flow cytometry (similar to C). **H.** Quantification of surface expression of ITGA5, as was done in D. **I.** Flow-cytometry analysis of cell-surface ITGA5 in VPS35L-knockout HeLa cells transiently expressing VPS35L FL-GFP, VPS35L SI-mOrange, or both constructs. Representative ITGA5 histograms are shown for populations defined by GFP and mOrange fluorescence, with unstained cells shown as a control. **J.** Quantification of ITGA5 MFI in the indicated populations, plotted relative to GFP+/mOrange− cells. Data reflect the aggregate results of three independent experiments. Scale bars, 10 µm for unzoomed images and 1 µm for enlarged images. All imaging and flow cytometry experiments were performed at least twice. Representative results are shown. Statistical significance was assessed by one-way ANOVA with Dunnett’s multiple-comparisons test. ** p<0.01; *** p<0.001; **** p<0.0001.

To more broadly characterize the cargo recycling defect, we used cell-surface biotinylation to label plasma membrane proteins for immunoprecipitation and subsequent quantification using mass spectrometry. VPS35L SI largely failed to restore the surface abundance of proteins altered by VPS35L loss, producing a profile that more closely resembled the VPS35L knockout condition than cells rescued with VPS35L FL (Fig. S3C, S3D, S3E), suggesting that VPS35L SI does not function within the general cargo sorting apparatus. Given this observation, and the ability of VPS35L SI to compete with VPS35L FL for binding to CCC, we next asked whether VPS35L SI could interfere with normal sorting when expressed together with VPS35L FL. VPS35L knockout cells were transfected with plasmids expressing fluorescently labelled VPS35L FL (AcGFP1) and VPS35L SI (mOrange). Within the population, cells expressing VPS35L FL (GFP+) had significant restoration of plasma membrane integrin a5 (ITGA5), while cells expressing VPS35L SI (mOrange+) alone produced little restoration compared with FL (Fig. 3I, 3J). Importantly, cells concurrently expressing both isoforms displayed reduced ITGA5 membrane localization, consistent with a model of functional inhibition through competition between the two isoforms for shared components of the trafficking machinery.

### VPS35L SI disrupts CCC-associated endosomal functions independently of VPS26C

Because VPS35L SI is strongly impaired in VPS26C binding, we asked whether loss of VPS26C was sufficient to reproduce the cellular changes observed with the splice isoform. We first compared cargo trafficking phenotypes in VPS35L SI expressing cells and VPS26C deficient cells. While VPS26C deficiency resulted in endosomal trapping of integrins which was rescued by VPS26C re-expression (Fig. S4A, S4B), Notch2 localization was unaffected by VPS26C deficiency (Fig. S4C, S4D), differing from the phenotype of VPS35L SI expressing cells. Thus, the functional defects of VPS35L SI was broader and its impact on cargo trafficking could not be fully explained by loss of VPS26C binding alone.

As noted earlier, Notch2 recycling is CCC-dependent (26), prompting us to examine CCC localization in VPS35L SI expressing cells and in VPS26C deficient contexts. Loss of VPS35L impaired COMMD1 localization to endosomes, and this defect was rescued by VPS35L FL, but incompletely rescued by VPS35L SI. In contrast, VPS26C loss did not induce a CCC localization defect (Fig. 4A, 4B). Loss of endosomal CCC has been reported to increase endosomal WASH recruitment, resulting in hyperactive actin polymerization at endosomal membranes, and clumping of WASH+ endosomes (23). Thus, given the observed CCC recruitment defect, we examined these phenotypes next. As has been described in CCC deficiency (23), FAM21 organization displayed increased puncta size and abundance in states of deficiency for VPS35L but not VPS26C (Fig. 4C). Furthermore, loss of VPS35L increased endosomal actin accumulation, which was rescued by VPS35L FL but not by VPS35L SI; in contrast, VPS26C loss did not produce a comparable phenotype (Fig. 4D, S4E). Together, these results show that VPS35L SI produces defects in CCC localization, FAM21 organization, and endosomal actin that are not explained by the loss of VPS26C binding alone.

**Figure 4.**
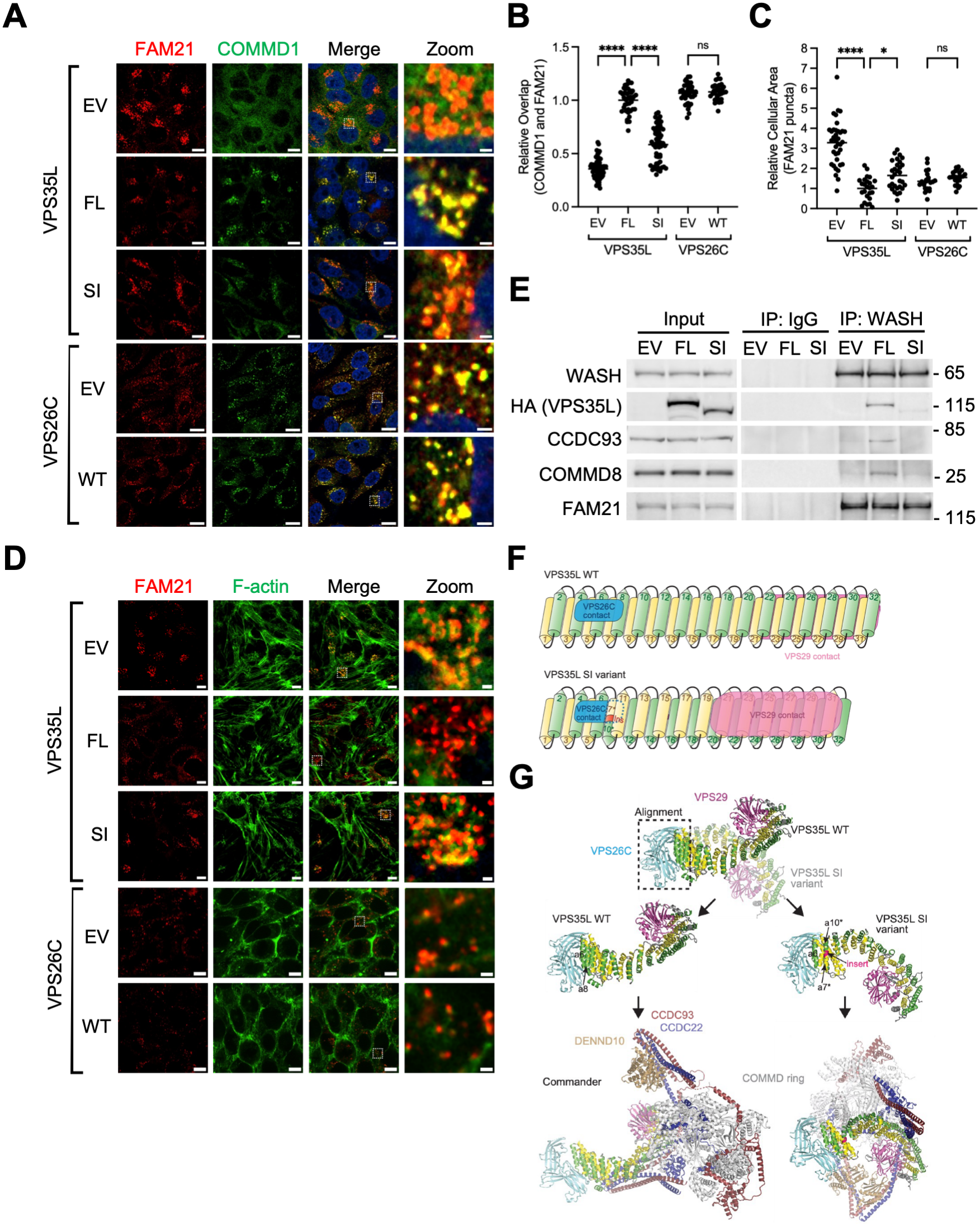
**A.** Representative confocal images of COMMD1 localization relative to FAM21 in VPS35L-knockout cells reconstituted with EV, VPS35L FL, or VPS35L SI, and in VPS26C-knockout cells reconstituted with EV or VPS26C WT. Cells were stained for COMMD1 and FAM21 **B.** COMMD1-FAM21 colocalization was quantified using Manders’ coefficient. Values were plotted relative to the VPS35L FL condition. **C.** Quantification of FAM21-positive area within manually segmented single-cell ROIs in the same cell lines. **D.** Representative confocal images of F-actin and FAM21 localization in the same groups shown in A. **E.** WASH immunoprecipitation from the indicated HeLa cell lines followed by immunoblotting for HA (tagged VPS35L), representative CCC components (CCDC93, COMMD8), and the WASH complex subunit FAM21. **F.** Annotated helical schematic of VPS35L FL and the impact of exon 13-14 splicing on the overall orientation of VPS35L SI. **G.** AlphaFold modelling of VPS35L FL and SI within the Commander complex. All imaging and pulldown experiments were performed at least twice. Representative results are shown. Statistical significance was assessed by one-way ANOVA with Dunnett’s multiple-comparisons test. Scale bars, 10 µm for unzoomed images and 1 µm for enlarged images.* p<0.05; **** p<0.0001.

### VPS35L SI exhibits reduced association with FAM21

FAM21 is required for the endosomal localization of several distinct proteins involved in endosomal recycling in cells, including VPS35L and the CCC complex (17). Given the localization defects noted, which could not be explained by loss of VPS26C binding alone, we posited that binding to FAM21 could be affected by the splicing event. Immunoprecipitation of the WASH complex from reconstituted cells demonstrated markedly reduced VPS35L SI association, coupled with reduced CCC association (Fig. 4E). Importantly, this was not due to the difference in expression levels seen in the reconstituted cell lines, as experiments performed using transient transfections of VPS35L FL and SI also displayed reduced association of the splice isoform to the WASH complex (Fig. S4F).

Returning to our structural models, we noted that deletion of exons 13 and 14 results in the disruption of the normal VPS35L helical repeat architecture, producing an overall conformation for VPS35L SI that is distinct from VPS35L FL (Fig. 4F). In the splice isoform, the loss of sequences around helix 8, would result in an inverted orientation of the subsequent helices in the C-terminal area of the protein, such that the relative orientation of the VPS26C and VPS29 binding surfaces are reversed in VPS35L SI compared to FL (Fig. 4F). When placed within the Commander complex, this inversion reorients VPS35L surfaces and would be predicted to assemble a very distinct Commander assembly (Fig. 4G), which we postulate is unable to interact with the WASH complex and be recruited normally to endosomes. Together with the binding data, these models support a mechanism in which splice-induced remodeling of the VPS35L helical scaffold weakens FAM21 interaction and thereby impairs CCC localization.

## Discussion

Here, we identify and characterize a naturally occurring VPS35L splice isoform generated by the skipping of exons 13 and 14. This isoform was detected across multiple cells and tissues and showed markedly reduced association with VPS26C while retaining substantial binding to CCC components. It additionally associated less efficiently with FAM21 and failed to localize normally to WASH+ endosomes. Based on our structural modelling, the VPS35L SI deletion rearranges the alpha-helical scaffold and thus may impact surfaces required for association with FAM21, which was previously demonstrated to be required for the endosomal localization of VPS35L (17). Further elucidation of the precise mechanism by which VPS35L and FAM21 associate will likely require reconstitution in vitro and structural analyses.

In addition, our work demonstrates that VPS35L, but not VPS26C, is an essential factor for the localization of CCC on WASH-positive endosomes. Loss of VPS35L impaired CCC localization, and this defect was restored by VPS35L FL but not by VPS35L SI. These effects on endosomal localization correlate with WASH complex binding, indicating that this interaction is critical to VPS35L and CCC recruitment to endosomes. Moreover, because loss of VPS26C did not produce a comparable CCC localization defect, we conclude that VPS35L supports CCC localization through a mechanism separable from its role in cargo sorting. It is interesting to note that effects on CCC endosomal localization correlate very well with the phenotype of exaggerated endosomal actin deposition, an indication of hyperactive WASH. Prior work had identified that deletion of CCC subunits (e.g., CCDC22, CCDC93 or COMMD3) gives rise to the hyperactive WASH phenotype; intriguingly, loss of the Retriever subunit VPS35L, but not VPS26C, produced a similar alteration (23). The discovery reported here that VPS35L is essential for endosomal CCC reconciles these prior observations and highlights the importance of understanding how VPS35L participates in this process.

The effects of VPS35L SI may depend more strongly on its abundance relative to VPS35L FL than on its absolute expression. Increasing SI expression progressively reduced the association of VPS35L FL with COMMD1, while co-expression of the two isoforms impaired the rescue of surface integrin levels. These observations suggest that VPS35L SI introduces a competing scaffold that binds CCC but does not efficiently support its endosomal recruitment. In cells, the splice isoform could provide a means of tuning endosomal trafficking without eliminating VPS35L or dismantling all of its associated complexes. Reducing VPS35L FL alone may be buffered until the protein becomes limiting, whereas even a modest amount of SI could affect trafficking if it competes with FL for a limiting pool of CCC, diverting it into assemblies which are poorly recruited to endosomes. The circumstances and mechanisms that may modulate VPS35L SI expression remain unclear at this point, but we anticipate that within the context of understanding how endosomal recycling is regulated, these questions will become increasingly important.

Taken together, these findings show that skipping exons 13 and 14 generates a VPS35L isoform that retains CCC binding but is impaired in its association with VPS26C and FAM21 and thus cannot support normal CCC recruitment to WASH-positive endosomes. This exon skipping event could therefore regulate cargo recycling by redistributing VPS35L and CCC away from normal endosomal assemblies.

## Materials and Methods

### Plasmids

All constructs were generated using standard molecular biology procedures. The VPS35L splice isoform expression vectors (in pEBB and pLVX backbones) were generated by PCR amplification of the previously described pEBB-VPS35L-2HA vector (7). The AcGFP1 and mOrange2 coding sequences were amplified from Addgene plasmids #26403 and #30175, respectively, using primers that added flanking NotI sites. Amplicons were digested with NotI, gel-purified, and ligated into linearized, dephosphorylated pEBB-VPS35L-2HA. Oligos used for cloning are listed in Table S1. All constructs were sequence verified.

### Cell culture

HEK293T (CRL-3216) and HeLa (CCL-2) cells were obtained from the American Type Culture Collection (Manassas, VA) and cultured in high-glucose Dulbecco’s modified Eagle’s medium (DMEM) supplemented with 10% fetal bovine serum (FBS) at 37 °C with 5% CO2. HEK293F cells were cultured in FreeStyle medium (Thermo Fisher) according to the manufacturer’s recommendations at 37 °C with 5% CO2. Cultures were tested periodically for *Mycoplasma spp*. using a PCR-based assay. A previously described clonal VPS35L KO HeLa cell line (7) was transduced with lentiviral vectors encoding the indicated HA-tagged VPS35L protein variants.

### RNA isolation and RT-PCR

293 or HeLa were detached by scraping, pelleted at 300 × g for 3 min, and washed once with 1× PBS. Tissues were stored in RNAlater Stabilization Solution (Thermo Fisher Scientific) and homogenized using a SPEX SamplePrep 1600 MiniG tissue homogenizer. Human PBMCs were isolated from whole blood by density-gradient centrifugation using lymphocyte separation medium according to the manufacturer’s instructions. Patient colon specimens were obtained from the University of Texas Southwestern Medical Center biorepository for the study of inflammatory GI disorders (IRB number STU112010-130). RNA was isolated using the RNeasy Mini Kit (Qiagen) according to the manufacturer’s protocol, and cDNA was synthesized using SuperScript VILO Master Mix (Thermo Fisher Scientific). For RT-PCR, an amount of cDNA corresponding to 5-10 ng of input RNA was used as the template for PCR with Platinum SuperFi PCR Master Mix (Thermo Fisher Scientific) for 30-35 cycles. Products were resolved on NuSieve agarose (Lonza) gels. Primer sequences used are provided in Table S1.

### Transcriptomics data analysis

Splice junction counts across the VPS35L locus were obtained from recount3 (27), which contains uniformly processed splice junction data from publicly available RNA-sequencing datasets in the Sequence Read Archive (SRA), or were downloaded from the GTEx portal (GTEx_Analysis_2025-08-22_v11_STARv2.7.11b_junctions.gct). Splice junctions overlapping VPS35L were extracted and assigned to individual exons by genomic coordinate using an R script (https://github.com/huangj4301/35l-splicing). Percent spliced out (PSO) was calculated as the proportion of total junction-spanning reads attributable to the exon-skipping junction. Intronic coverage (ENCODE ENCSR000CPQ, ENCSR000CPP) was calculated as the average RNA-sequencing coverage per nucleotide across each annotated intron and normalized to the mean of the corresponding values for its two flanking exons. For long-read analysis, long-read RNA-sequencing datasets from ENCODE (ENCSR989ZYL, ENCSR388RWE, ENCSR113MEY, ENCSR589FUJ) were visualized at the VPS35L locus using the Integrative Genomics Viewer (IGV). Individual reads were examined for splice-junction patterns and classified as supporting full-length or alternative VPS35L transcript structures according to the exons included or skipped.

### Immunofluorescence staining

Immunofluorescence staining was performed as previously described (10, 13, 17, 23). Cells were fixed with ice-cold 4% paraformaldehyde in 1× PBS for 18 min at room temperature in the dark and permeabilized with 0.15% Surfact-Amps X-100 (catalog no. 28314; Thermo Fisher Scientific) in 1× PBS for 4 min. Coverslips were rinsed once with 1× PBS and incubated in blocking buffer (5% goat serum, 1% glycerol, 0.1% BSA, 0.1% fish-skin gelatin, 0.04% sodium azide in 1× PBS) for 30 min at 4 °C in a humidified chamber. Coverslips were then incubated with primary antibodies diluted in blocking buffer overnight at 4 °C. Coverslips were washed four times with 1× PBS for 5 min at room temperature, incubated in blocking buffer for 30 min at 4 °C, and then incubated with secondary antibodies for 2 h at 4 °C in a humidified chamber. All antibodies used listed in Table S1. Coverslips were washed four times with 1× PBS for 5 min at room temperature, stained with Hoechst 33258 (1:500 in 1× PBS), washed once with 1× PBS, and mounted on slides using SlowFade antifade reagent (Life Technologies). Images were acquired using a Nikon AXR confocal microscope equipped with a 60×/1.4-NA oil-immersion objective and operated using NIS-Elements AXR software (version 5.42.03; Nikon).

### Transfection and lentiviral methods

Lentiviral vector production, transduction, and selection were performed using a previously described method (1, 2, 3). For transient transfection experiments, HeLa cells were transfected using X-tremeGENE HP (Roche) according to the manufacturer’s instructions and cultured for at least 48 h before analysis.

### CRISPR-mediated gene editing

CRISPR-Cas9 ribonucleoprotein (RNP) complexes were assembled by combining 350 pmol sgRNA with 350 pmol recombinant Cas9-GFP, adjusting the volume to 15 μL with 1× PBS, and incubating the mixture for 15 min at room temperature. HEK293F cells were pelleted, washed with 1× PBS, and resuspended in supplemented SF Nucleofector Solution (Lonza) according to the manufacturer’s instructions. RNP complexes were mixed with a single-stranded donor oligonucleotide immediately before electroporation using a 4D-Nucleofector (Lonza) with program X-001. The sequences of gRNA and repair templates used are listed in Table S1. Cells were recovered in prewarmed culture medium containing Alt-R HDR Enhancer (Integrated DNA Technologies) and then maintained under the culture conditions described above for downstream processing and analysis. Clonal populations were isolated by limiting dilution in 96-well plates.

### Quantitative image analysis

Manders’ coefficients were calculated using the EzColocalization plugin in Fiji (version 1.54) within manually outlined regions of interest. For each region, the intensity threshold for each fluorescence channel was set independently to retain the brightest 10% of pixels. For each channel pair, we plotted only the Manders’ coefficient describing the fraction of signal in the tested channel (for example, cargo or HA-VPS35L) that overlapped with the endosomal marker channel (for example, FAM21 or EEA1). The reciprocal coefficient, describing the fraction of marker signal overlapping the tested channel, was not plotted. Where indicated in the figure legends, coefficients were subsequently normalized to the specified control condition. Data were processed in Excel and plotted using Prism (version 9.5.1, GraphPad Software). For assessment of FAM21 puncta, FAM21 signal thresholds were set using a fixed intensity cutoff applied consistently across conditions, and the threshold-positive area was calculated for each cell and expressed relative to total cell ROI area, plotted relative to the VPS35L FL condition.

### Animals

All mice used in this study came from the C57BL/6J genetic background. All animal procedures, including tissue collection, were approved by the Institutional Animal Care and Use Committee (IACUC) at the University of Texas Southwestern Medical Center and conducted in accordance with institutional guidelines.

### Mammalian protein extraction, immunoblotting, and immunoprecipitation

Cell lysates were prepared in Triton X-100 lysis buffer (25 mM HEPES, 100 mM NaCl, 10 mM DTT, 1 mM EDTA, 10% glycerol, and 1% Triton X-100) or in MRB buffer (20 mM HEPES, 50 mM potassium acetate, 1 mM EDTA, 200 mM D-sorbitol, and 0.1% Triton X-100). Mouse liver lysates were prepared in tissue lysis buffer (50 mM Tris-HCl, pH 7.5, 250 mM NaCl, 3 mM EDTA, 3 mM EGTA, 1% Triton X-100, 0.5% NP-40, and 10% glycerol). All buffers were supplemented with Halt Protease and Phosphatase Inhibitor (Thermo Fisher Scientific). Livers were minced, rinsed once with 1× PBS, suspended in lysis buffer, and homogenized using a SPEX SamplePrep 1600 MiniG tissue homogenizer. Protein concentrations were determined using Bradford reagent (Bio-Rad). Immunoprecipitation, SDS-PAGE, and immunoblotting were performed as previously described (4). All antibodies used are listed in Table S1. Immunoblot images were acquired using a ChemiDoc imaging system (BioRad) and analyzed using Fiji (version 1.54).

### Cell surface biotinylation

Cell-surface biotinylation was performed as previously reported (2). Briefly, cells were incubated with Sulfo-NHS-SS-biotin (Pierce) in biotinylation buffer (10 mM triethanolamine, 150 mM NaCl, and 2 mM CaCl2, pH 8.0) for 30 min at 4 °C. Cells were then lysed in Tris lysis buffer (50 mM Tris-HCl, pH 7.4, 150 mM NaCl, 1% NP-40, 0.5% sodium deoxycholate, 5 mM EDTA, and 5 mM EGTA) supplemented with Halt Protease and Phosphatase Inhibitor (Thermo Fisher Scientific).

Biotinylated proteins were captured using NanoLink streptavidin magnetic beads (Solulink). The beads were washed three times with lysis buffer, once with high-salt buffer (50 mM Tris-HCl, pH 7.4, and 500 mM NaCl), and once with low-salt buffer (10 mM Tris-HCl, pH 7.4, and 5 μM biotin). Bead-bound proteins were eluted twice with elution buffer (PBS, 6 M urea, 0.2% [w/v] SDS, and 100 mM DTT) at 65 °C for 30 min, and the two eluates were pooled. For TMT proteomics, eluted proteins were submitted in solution directly to the UT Southwestern Proteomics Core Facility.

### Flow cytometry

Cells were detached from plates using a cell scraper in 1× PBS and centrifuged at 300 × g for 3 min. Cell pellets were washed once by resuspension in 1× PBS and centrifuged again. For ITGB1 staining, cells were resuspended in FACS buffer (1× PBS, 1% BSA, and 0.05% sodium azide) containing FITC-conjugated anti-ITGB1 antibody or an FITC-conjugated IgG control and incubated for 1 h on ice, protected from light. For ITGA5 staining, cells were resuspended in FACS buffer containing an anti-ITGA5 antibody and incubated for at least 1 h, washed three times with 1 mL FACS buffer, and then incubated with a secondary antibody for 1 h. All antibodies used are listed in Table S1. Cells were subsequently washed three times. Samples were analyzed by the UT Southwestern Flow Cytometry Core using a Cytek Aurora instrument. Data were analyzed using FlowJo (version 10) and plotted using (version 9.5.1, GraphPad Software).

### AlphaFold prediction and analysis

The AlphaFold web tool was used to generate all models. Models were generated using random seeds. Structural alignments and figures were generated using PyMOL version 2.5.4 or ChimeraX version 1.7.1.

### Label-free proteomics

Gel samples were digested overnight with trypsin (Pierce) following reduction and alkylation with DTT and iodoacetamide (Sigma–Aldrich). Peptides were extracted from the gel, dried, and underwent solid-phase extraction cleanup with an Oasis HLB μelution plate (Waters). The resulting peptides were reconstituted in 10μL of 2% (v/v) acetonitrile (ACN) and 0.1% trifluoroacetic acid in water. Of this sample, 2 μL was injected onto an Orbitrap Fusion Lumos mass spectrometer (Thermo) coupled to an Ultimate 3000 RSLC-Nano liquid chromatography system (Thermo). Samples were injected onto a 75 μm i.d., 75-cm long EasySpray column (Thermo): mobile Phase A contained 2% (v/v) ACN and 0.1% formic acid in water, and Mobile Phase B contained 80% (v/v) ACN, 10% (v/v) trifluoroethanol, and 0.1% formic acid in water. Peptides were eluted with a gradient from 0-28% mobile phase B over 90 min. The mass spectrometer was operated in positive ion mode with a source voltage of 2.5 kV and an ion transfer tube temperature of 300°C. MS scans were acquired at 120,000 resolution in the Orbitrap and up to 10 MS/MS spectra were obtained in the Orbitrap for each full spectrum acquired using higher-energy collisional dissociation (HCD) for ions with charges 2-7. Dynamic exclusion was set for 25 seconds after an ion was selected for fragmentation.

Raw MS data files were analyzed using Proteome Discoverer v.3.3 (Thermo), with peptide identification performed using Sequest HT searching against the human reviewed protein database from UniProt (downloaded December 31, 2025, 20327 entries). Precursor and fragment tolerances of 10 ppm and 0.6 Da were specified, and up to three missed cleavages were allowed. Carbamidomethylation of Cys was set as a fixed modification, with oxidation of Met set as a variable modification. The false-discovery rate (FDR) cutoff was 1% for all peptides and proteins. The sum of peak intensities for all peptides matched to a protein were used as protein abundance values. Normalization was performed such that the sums of the abundance values were equal for all samples in the comparison. These normalized values were input into Argonaut (version 2.0) for further analysis, with missing values imputed based on a left-censored missing value algorithm.

### TMTpro proteomics

The proteins eluted from the streptavidin beads underwent disulfide bond reduction and alkylation with tris(2-carboxyethyl)phosphine (TCEP, Sigma–Aldrich, 646547-10x1ML) and iodoacetamide (IAA, Sigma-Aldrich, I1149-5G) at room temperature. Proteins were then digested overnight with trypsin (Thermo, 90059) using an S-Trap micro (Protifi, C002-MICRO-0080PK). The peptide eluates from the S-Traps were dried and reconstituted in 100 mM TEAB buffer. The TMTpro 18plex Isobaric Mass Tagging Kit (Thermo) was used to label the samples as per the manufacturer’s instructions, quenched with 5% hydroxylamine, and the samples were combined. 100 uL of the combined sample underwent solid-phase extraction cleanup with an Oasis HLB μelution plate (Waters) and the resulting peptides were reconstituted in enough reconstitution buffer (2% (v/v) acetonitrile (ACN) and 0.1% trifluoroacetic acid in water) to bring the concentration to 0.5 mg/mL via NanoDrop A205.

Samples were analyzed on a Thermo Orbitrap Eclipse MS system coupled to an Ultimate 3000 RSLC-Nano liquid chromatography system. Samples were injected onto a 75 um i.d., 75-cm long EasySpray column (Thermo) and eluted with a gradient from 0-28% buffer B over 180 min at a flow rate of 250 nL/min. Buffer A contained 2% (v/v) ACN and 0.1% formic acid in water, and buffer B contained 80% (v/v) ACN, 10% (v/v) trifluoroethanol, and 0.1% formic acid in water. at a flow rate of 250 nl/min. Spectra were continuously acquired in a data-dependent manner throughout the gradient, acquiring a full scan in the Orbitrap (at 120,000 resolution with a standard AGC target) followed by MS/MS scans on the most abundant ions in 2.5 s in the ion trap (turbo scan type with an intensity threshold of 5,000, CID collision energy of 35%, standard AGC target, maximum injection time of 35 ms and isolation width of 0.7 m/z).

Charge states from 2-6 were included. Dynamic exclusion was enabled with a repeat count of 1, an exclusion duration of 25 s and an exclusion mass width of ± 10 ppm. Real-time search was used for selection of peaks for SPS-MS3 analysis, with searched performed against the human reviewed protein database from UniProt (downloaded December 31, 2025, 20327 entries). Up to 1 missed tryptic cleavage was allowed, with carbamidomethylation (+57.0215) of cysteine and TMTpro reagent modification (+304.2071) of lysine and peptide N-termini used as static modifications and oxidation (+15.9949) of methionine used as a variable modification. MS3 data were collected for up to 10 MS2 peaks which matched to fragments from the real-time peptide search identification, in the Orbitrap at a resolution of 50,000, HCD collision energy of 55%, and a scan range of 100–500.

Protein identification and quantification were done using Proteome Discoverer v.3.3 (Thermo). Raw MS data files were analyzed against the same human protein database that was used for the real-time search. Both Comet and SequestHT with INFERYS Rescoring were used, with carbamidomethylation (+57.0215) of cysteine and TMTpro reagent modification (+304.2071) of lysine and peptide N-termini used as static modifications and oxidation (+15.9949) of methionine used as a variable modification. The Reporter Ions Quantifier node within Proteome Discoverer was used for quantitation, using reporter ion intensities. At least one unique peptide was required for a protein to be considered. Unique and razor intensities were summed for all peptides matched to a protein for protein quantitation. The false-discovery rate (FDR) cutoff was 1% for all peptides and proteins. Further normalization was performed by using the sums of the protein abundances in each to correct for discrepancies in sample amount in each channel. These normalized values were input into Argonaut (version 2.0) for further analysis, with missing values imputed based on a left-censored missing value algorithm. Transmembrane domain annotations were downloaded from Uniprot for proteins of interest.

### Reproducibility and statistical analysis

To assess statistical significance, one-way ANOVA with Dunnett’s post-hoc test was applied to compare multiple groups with one control group. Two-group comparisons were assessed using an unpaired two-sided t-test with Welch’s correction. A p value of <0.05 was considered statistically significant. Unless otherwise indicated, error bars represent standard error of the mean. All experiments were performed in at least two independent replicates.

### Data, materials, and software availability

The mass spectrometry proteomics data have been deposited to the ProteomeXchange Consortium via the MassIVE repository with the dataset identifier PXD084306 and MassIVE identifier MSV000103253. All other data and methods are included in the manuscript and/or the supporting information.

## Acknowledgments

We thank members of the Burstein Lab for helpful discussions during the preparation of this manuscript. We also thank the Andrew Lemoff (Proteomics Core) and the Angela Mobley (Flow Cytometry Core) at UT Southwestern for their technical support. Funding from NIH supported the work of E.B. (R01HL179813, R01DK107733), B.C. (R01HL179813), and D.D.B. (R01DK107733).

## Author Contributions

J.H., A.S., and E.B. designed research; J.H., A.S., J.Y., Q.L., and R.G.P. B.C. performed research; J.H., A.S., J.Y., Q.L., R.G.P., D.D.B., B.C., E.B. analyzed data; and J.H. and E.B. wrote the paper.

---

**Figure S1.**
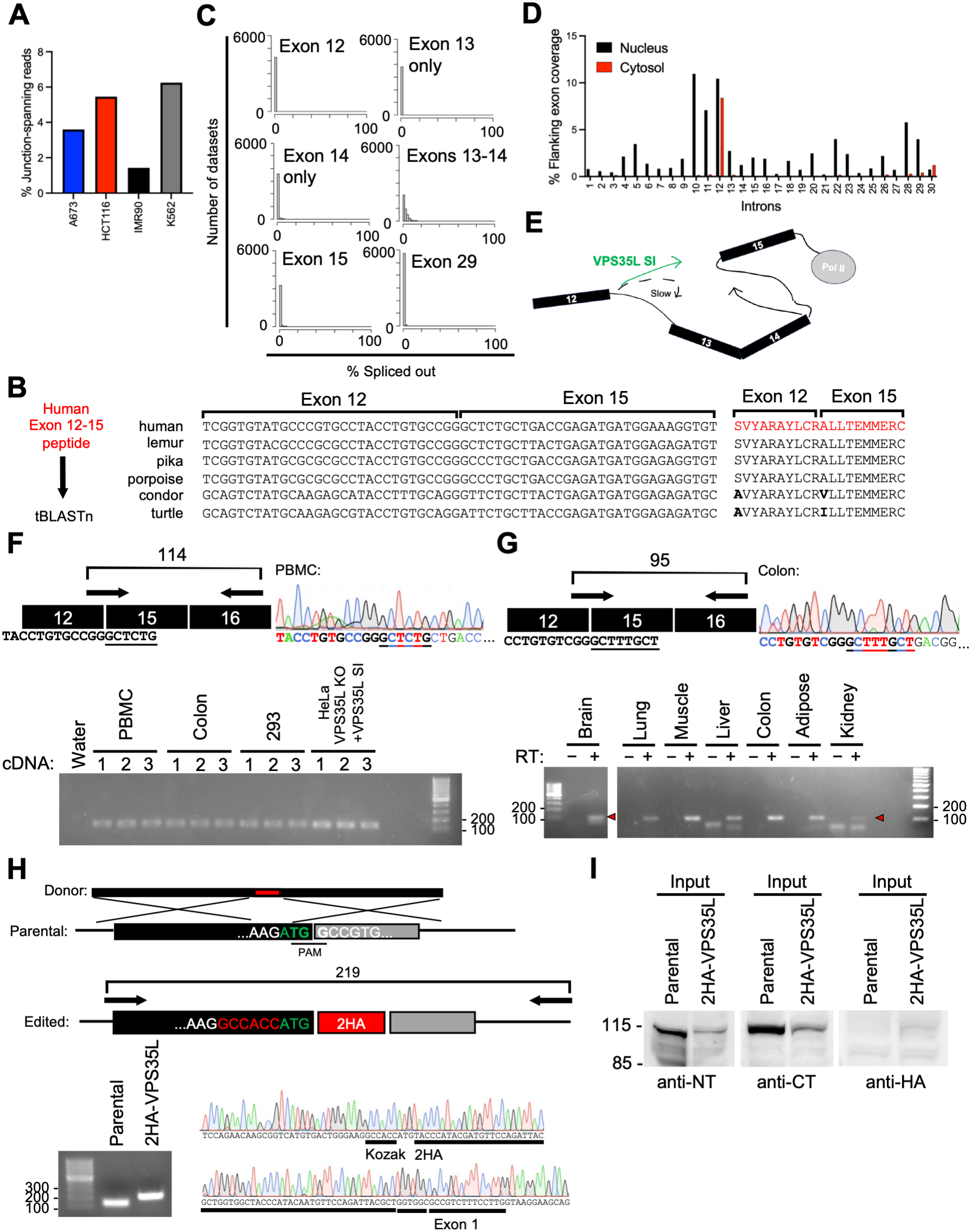
**A.** Frequency of VPS35L exon 12-15 junction reads in publicly available long-read RNA-sequencing datasets from the indicated human cell lines. Values are expressed as the percentage of total reads which span the 12-15 region. **B.** Conservation analysis of the VPS35L exon 12-15 splice junction. A peptide sequence (red text) spanning the predicted human exon 12-15 junction was used for tBLASTn search, identifying transcripts encoding the same junction in multiple vertebrate species. Representative aligned junction-spanning peptide sequences and transcript sequences are shown from various vertebrate species. **C.** Distribution of exon skipping events across publicly available RNA-sequencing datasets. Histograms show the percentage of reads supporting skipping of the indicated VPS35L exon or exons, including the exon 13-14 skipping event, across individual datasets. **D.** Expression of *VPS35L* introns in publicly available RNA-sequencing datasets from the indicated cellular compartment in HeLa cells. Mean coverage across each intron was expressed as a percentage of the mean coverage of its two flanking exons. Bars show the mean of two experimental replicates analyzed. **E.** VPS35L exon skipping. During transcription by RNA polymerase II (Pol II), splicing joins exon 12 to exon 15, bypassing exons 13 and 14 to generate VPS35L SI. This process may be enhanced by inefficient splicing of intron 12. **F.** VPS35L SI specific RT-PCR using a forward primer spanning the VPS35L exon 12-15 junction and a reverse primer in exon 16 (expected product 114 bp) in human cells, including HEK293T or HeLa, human colon tissue, and HeLa cells exclusively expressing VPS35L SI (VPS35L KO line reconstituted with VPS35L SI). PCR reaction using water included as control; numbers indicate reactions performed in technical triplicates. **G.** RT-PCR detection of the exon 12-15 splice junction in the indicated mouse tissues using a junction-spanning forward primer and an exon 16 reverse primer. The expected product (95 bp) is indicated (red arrow), with matched reactions lacking reverse transcriptase included as controls. **H.** Schematic of the strategy used to generate a clonal cell line expressing endogenous N-terminally 2×HA-tagged VPS35L. The repair template includes a 2×HA sequence introduced immediately downstream of the endogenous *VPS35L* start codon, homology arms flanking the inserted sequence indicated. Primer positions used for PCR confirmation of gene editing are indicated, as well as the expected products corresponding to parental and edited versions of the locus. Sanger sequencing traces of the edited amplicon are shown alongside the expected sequence. **I.** Immunoblotting of representative input samples of 293F cells used in pulldown experiments shown in Fig. 1E.

**Figure S2.**
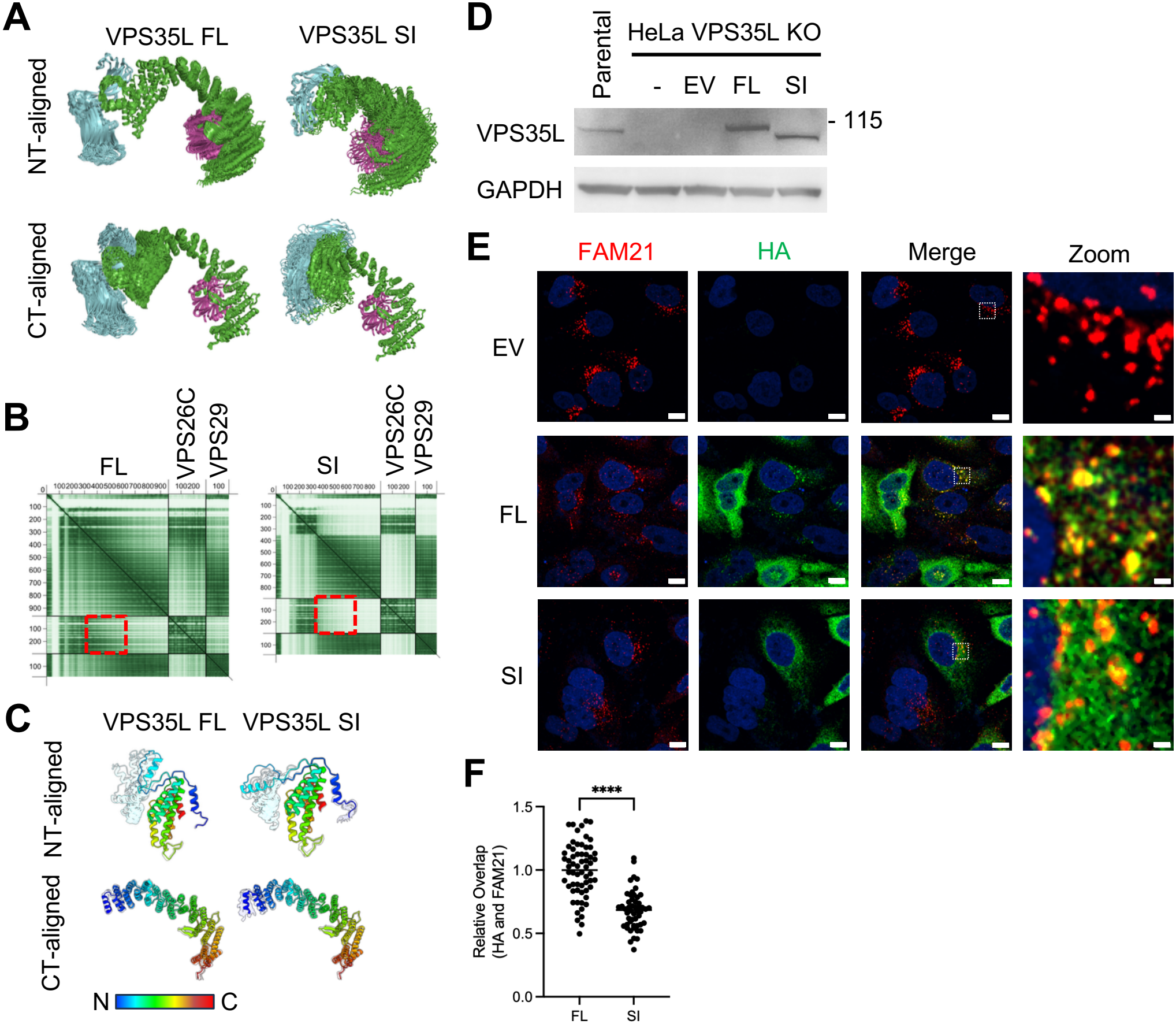
**A.** Structural models of Retriever complexes containing V PS35L full length (FL) or splice isoform (SI). A total of 25 models were aligned using either the N-terminal amino acids (a.a. 110-342) or C-terminal (FL, SI; a.a. 409-963, 343-896 respectively) constant regions of VPS35L. **B.** Predicted aligned error (PAE) plots from AlphaFold models of Retriever complexes containing VPS35L full length (FL) or splice isoform (SI), together with VPS26C and VPS29. The region corresponding to the VPS35L-VPS26C interface is indicated by the dashed red boxes. **C.** Structural alignment of VPS35L FL and SI in isolation. The N-terminal regions immediately preceding the skipped segment (FL, amino acids 110-342; SI, amino acids 110-342) and the C-terminal regions immediately following the skipped segment (FL, amino acids 409-963; SI, amino acids 343-896) were aligned from 25 total VPS35L models and visualized separately. **D.** Immunoblot analysis of parental HeLa cells and VPS35L-knockout HeLa cells expressing empty vector (EV), VPS35L FL, or VPS35L SI. GAPDH is shown as a loading control. **E.** Representative confocal images of VPS35L-knockout HeLa cells reconstituted with EV, HA-tagged VPS35L FL, or HA-tagged VPS35L SI and stained for HA (green), FAM21 (red), and nuclei (blue). Enlarged regions are shown at right. Scale bars, 10 µm for unzoomed images and 1 µm for enlarged images. Imaging experiment was performed three times. Representative results are shown. **F.** Quantification of the results shown in E. Individual cells were first manually outlined to define regions of interest (ROIs), after which an intensity threshold corresponding to the top 10% of signal was applied within the segmented ROIs. HA-FAM21 colocalization was then quantified using Manders’ coefficient and plotted as values relative to the FL condition. Statistical significance was assessed by one-way ANOVA with Dunnett’s multiple-comparisons test. **** p<0.0001.

**Figure S3.**
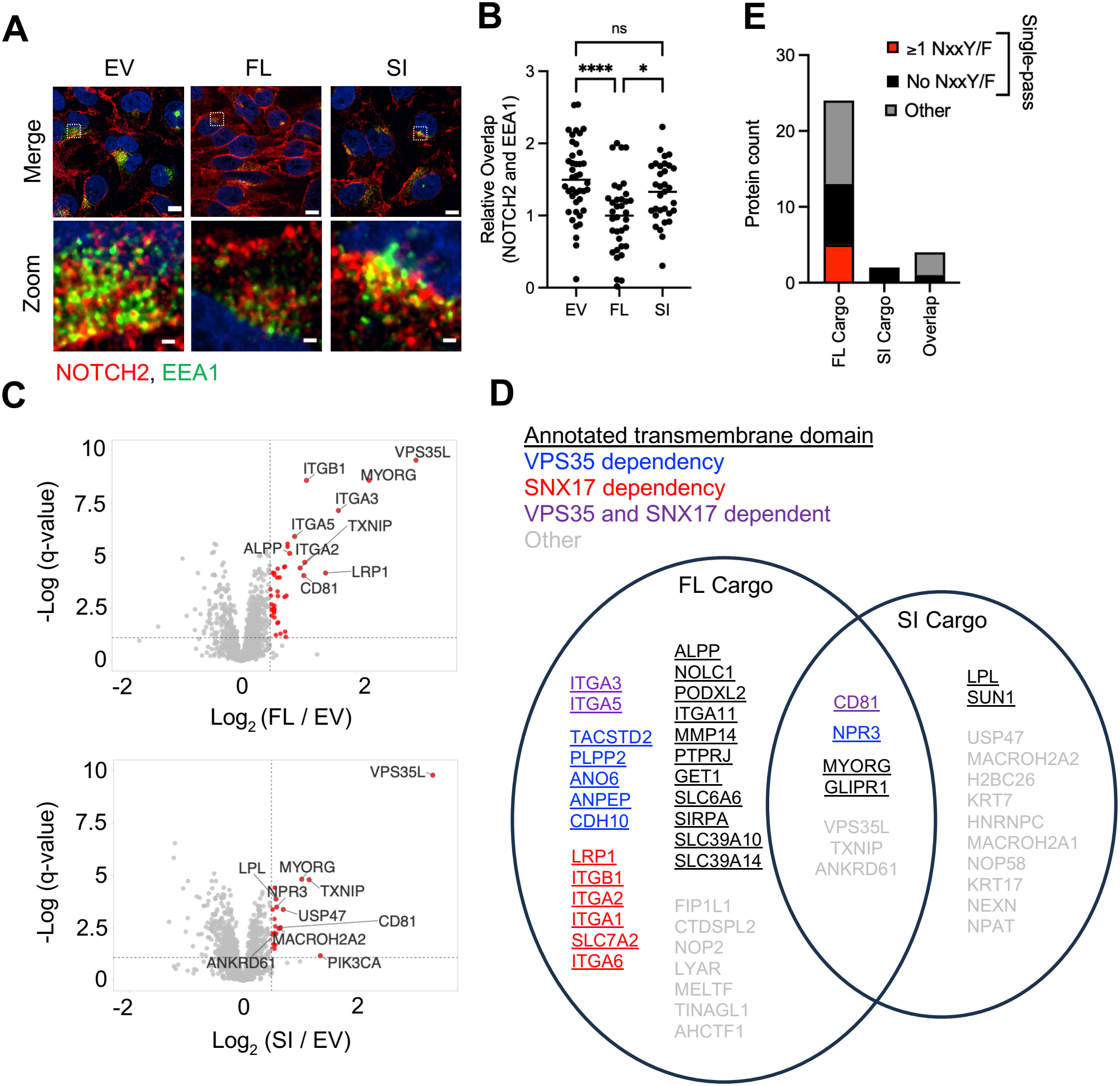
**A.** Representative confocal images and quantification of NOTCH2 localization relative to EEA1 in VPS35L-knockout HeLa cells reconstituted with EV, VPS35L FL, or VPS35L SI. Cells were stained for NOTCH2 (red), EEA1 (green), and nuclei (blue), with enlarged regions shown below. **B.** NOTCH2-EEA1 colocalization was quantified using Manders’ coefficient and plotted relative to the EV condition. **C.** Analysis of cell-surface proteins isolated by surface biotinylation followed by streptavidin pulldown and mass spectrometry. Volcano plots show changes in surface protein abundance in VPS35L FL relative to EV and VPS35L SI relative to EV. Statistical significance was assessed using two-sided Student’s t-tests followed by Benjamini–Hochberg false discovery rate correction for multiple comparisons. **D.** Venn diagram summarizing surface proteins rescued by VPS35L FL expression and/or VPS35L SI expression. Only proteins passing an arbitrary log-transformed fold-change cutoff of 0.5 are shown. Previously reported VPS35-dependent and SNX17-dependent cargoes are highlighted in blue and red respectively, proteins dependent on both shown in purple (4). **E.** Classification of proteins presented in D according to NxxY/F motif presence. Transmembrane annotations were obtained from UniProt using bulk annotation of the relevant protein sets, and proteins were grouped as single-pass transmembrane proteins containing or lacking an NxxY/F motif, or as Other (gray) non-transmembrane domain containing proteins. Statistical significance was assessed by one-way ANOVA with Dunnett’s multiple-comparisons test. Scale bars, 10 µm for unzoomed images and 1 µm for enlarged images. ns, not significant; * p<0.05; **** p<0.0001.

**Figure S4.**
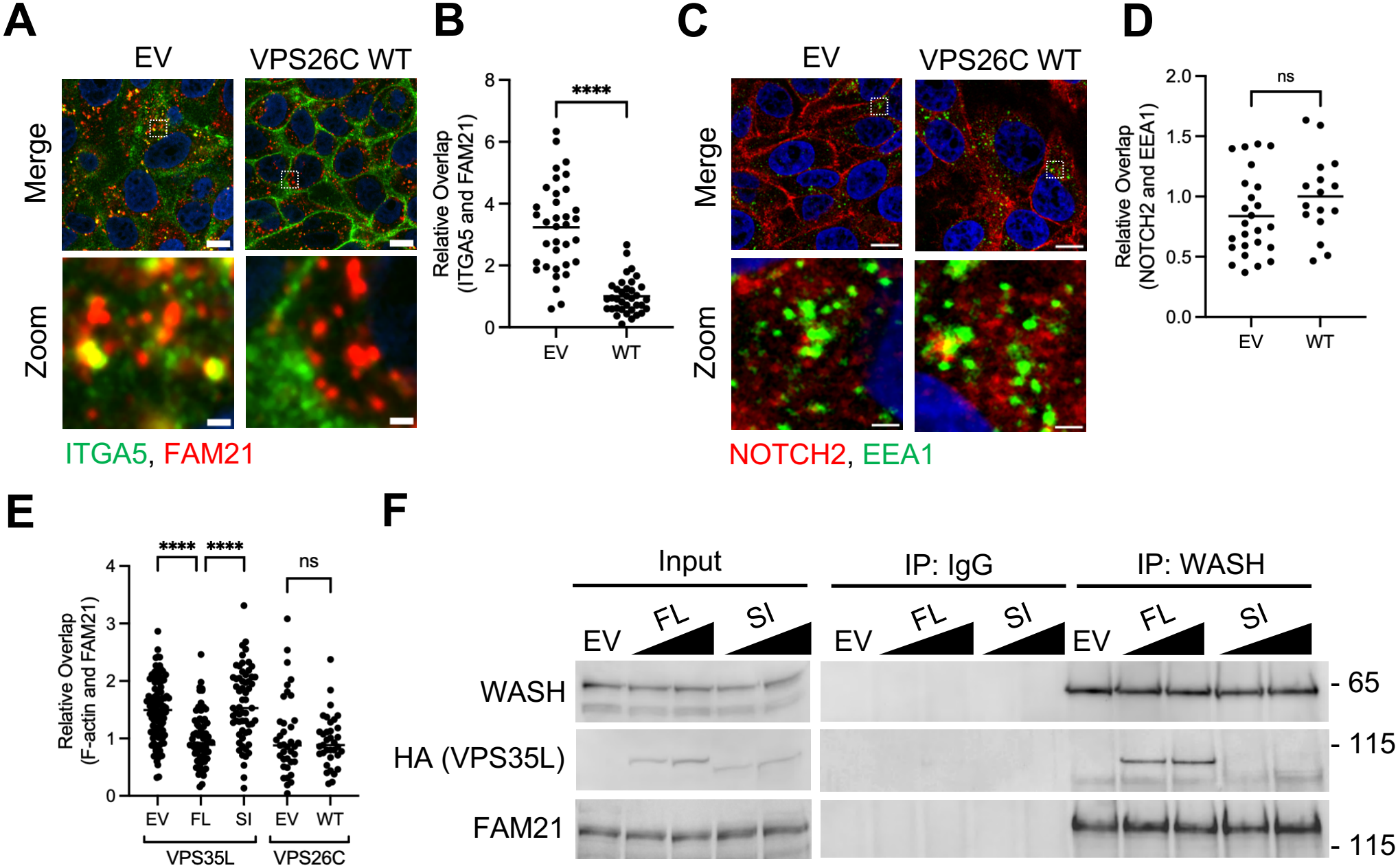
**A.** Representative confocal images ITGA5 in VPS26C-knockout HeLa cells reconstituted with EV or VPS26C WT. **B.** Quantification of ITGA5 localization on FAM21+ structures by Manders’ colocalization and plotted as fold compared to wild-type VPS26C reconstituted cells. **C.** Similar to A, but cells stained for NOTCH2. **D.** Quantification of NOTCH2 localization on FAM21+ structures, as shown in B. **E.** Quantification of F-actin-FAM21 overlap by Manders’ colocalization in the images shown in Fig 4D. Values were plotted relative to the VPS35L FL condition. **F.** HEK293T cells were transiently transfected with increasing amounts of HA-tagged VPS35L FL or SI to simulate conditions yielding comparable expression of the two isoforms. WASH was then immunoprecipitated and associated VPS35L was detected by HA immunoblotting. Statistical significance was assessed by one-way ANOVA with Dunnett’s multiple-comparisons test. Scale bars, 10 µm for unzoomed images and 1 µm for enlarged images. ns, not significant; **** p<0.0001.

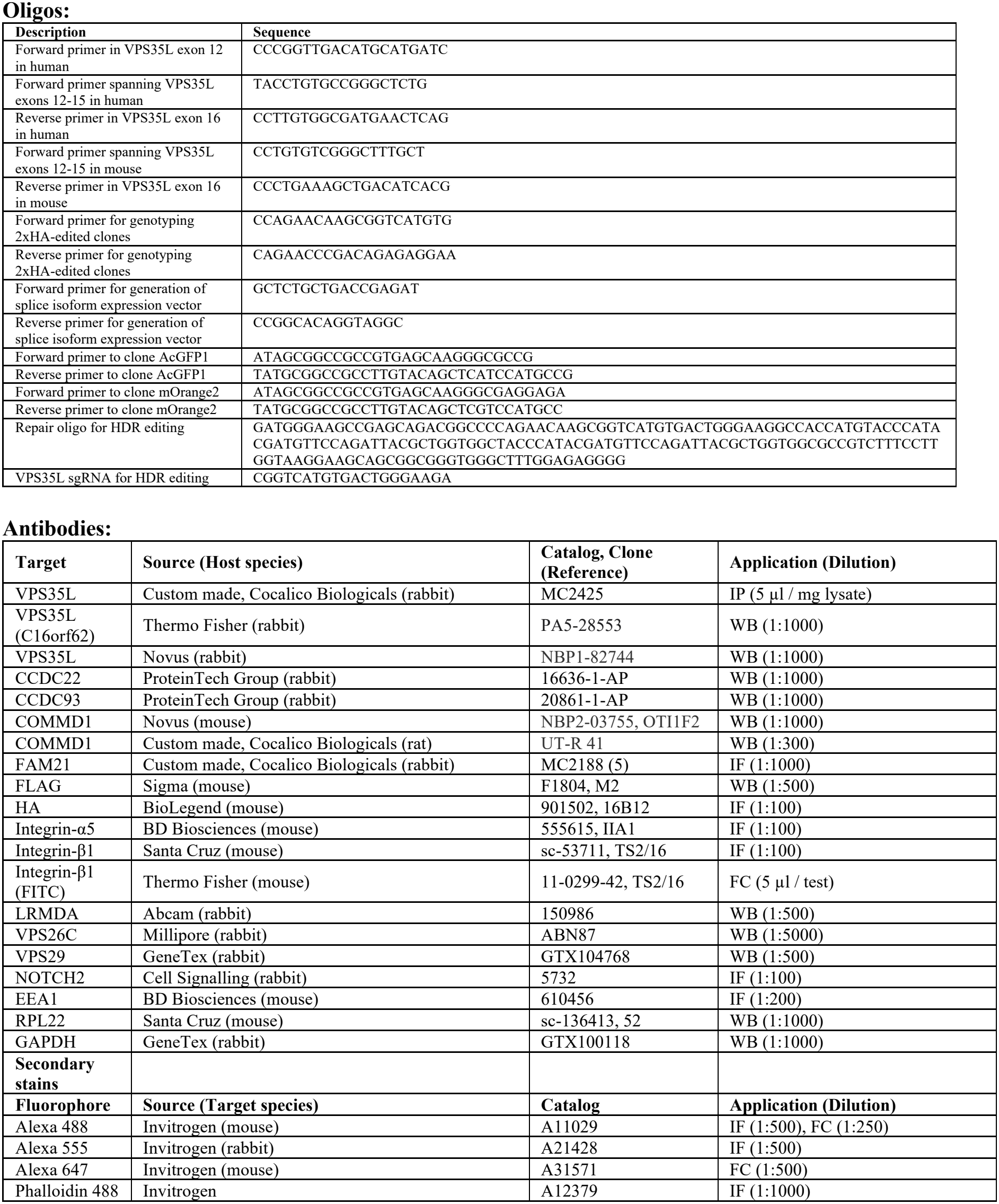

**Dataset S1 (separate file).** VPS35L isoform interactomes determined by label-free proteomics of HA immunoprecipitates from HeLa VPS35L knock-out cell lines expressing EV, FL, or SI. Protein abundance values are provided. Three technical replicates are shown for each condition.

**Dataset S2 (separate file).** TMT proteomics analysis of biotinylated cell surface fractions from HeLa VPS35L knock-out cell lines expressing EV, FL, or SI. Protein abundance values are provided. Six technical replicates are shown for each condition.

